# Influence of Intracellular Fatty Acid Binding Protein 1 on the Inhibition of Cytochrome P450 3A4 by Ritonavir

**DOI:** 10.64898/2026.12.03.771109

**Authors:** Heather A. Hartmann, Hamilton G. Essex, Destiny L. D. Proffett, F. Peter Guengerich

**Author notes:** Corresponding Author: F. Peter Guengerich – Department of Biochemistry, Vanderbilt University School of Medicine, Nashville, TN, 37232, U.S.A.

## Abstract

A role has been demonstrated for the abundant liver cytosolic fatty acid binding protein (FABP1) in binding drugs and as a factor in cytochrome P450 (P450) 3A4 in vitro/in vivo predictions. We identified moderately tight binding of FABP1 with a classic P450 3A4 inhibitor, ritonavir (*K*_d_ 0.34 µM). The addition of increasing concentrations of FABP1 restored the ritonavir-inhibited P450 3A4 activity towards two classic substrates, testosterone and terfenadine, and in vitro oxidation data could be modeled with individual rate constants. Also, the ritonavir-inhibited testosterone 6β-hydroxylation activity in human liver microsomes could be rescued by the addition of human liver cytosol, rationalized by the model. Thus, the binding of both substrates and inhibitors to FABP1 can contribute to in vitro/in vivo pharmacokinetic predictions allowing for better predictions of drug-drug interactions.

## INTRODUCTION

Cytochrome P450 (P450) enzymes continue to dominate the metabolism of small molecule drugs. P450 3A4 is the most prominent,^1^ due in part to the high abundance of this enzyme in human liver^2^ and small intestine^3^ and to its substrate promiscuity and large active site,^4^ making it a player even in the metabolism of higher molecular weight candidates (e.g., PROTAC drugs). This P450 is the one most implicated in drug-drug interactions, in part because of those properties plus its ability to accommodate inhibitors, bind multiple molecules simultaneously, and its inducibility through the PXR regulatory mechanism. Although P450 3A4 has been formally studied for more than 40 years,^5^ many aspects of this enzyme still remain enigmatic. Another protein of interest that has very broad specificity for many classes of hydrophobic molecules is liver fatty acid binding protein (FABP1), which accounts for 5-10% of the total protein in liver cytosol.^6^ Only recently have the potential roles of intracellular binding proteins been considered in pharmacokinetic models.

A common problem in pharmaceutical development is that drugs may be metabolized too rapidly to be effective (i.e., short *t*_1/2_) and thus must be administered frequently (e.g., ≥3× daily).^7^ P450 drug-drug interactions are also a major issue, in that the inhibitor can slow clearance and lead to high plasma and cellular drug levels, with detrimental consequences (e.g., pharmacological hyperactivity). Occasionally this can be beneficial and drugs like ritonavir, a P450 3A4 inhibitor, have been co-administered with a primary drug as “boosters,” thereby blocking the enzyme that catalyzes the metabolism of the active compound.^8^ For instance, ritonavir and a primary drug, nirmatrelvir, together form the useful Covid drug Paxlovid^®^. Nirmatrelvir blocks a key protease from being multiplied while ritonavir acts as a booster to attenuate the breakdown of nirmatrelvir. However, this booster is not helpful in every case, and there can be harmful drug side effects.^9^ A need exists for better models to predict inhibitor-drug interactions for metabolism.

While the non-specific binding of FABP1 to various classes of hydrophobic molecules – including lipids, steroids, and drugs^6, 10^ – has been demonstrated, the effect of FABP1-binding on the metabolism of these molecules has not been thoroughly studied. Two earlier reports from our group supported a role of FABP1 in directly interacting with P450 enzymes to transfer substrates for metabolism, considering the reactions of P450 4A11 (a fatty acid ω-oxidase) with fatty acids^11^ and P450 3A4 with drugs (diazepam and sulfinpyrazone).^12^ The Isoherranen group has further demonstrated via pharmacokinetic simulations that FABP1 binding to drugs can alter hepatic drug concentrations compared to traditional models that exclude FABP1.^10, 13–15^ Accordingly, we considered that P450 inhibitors might also bind to FABP1 and hypothesized that direct transfer to P450 enzymes might alter their inhibition characteristics. In a preliminary hypothetical model (Scheme 1), we considered the effect of FABP1 binding to a P450 inhibitor on the expected free concentration of the inhibitor in a cell.

**Scheme 1.**
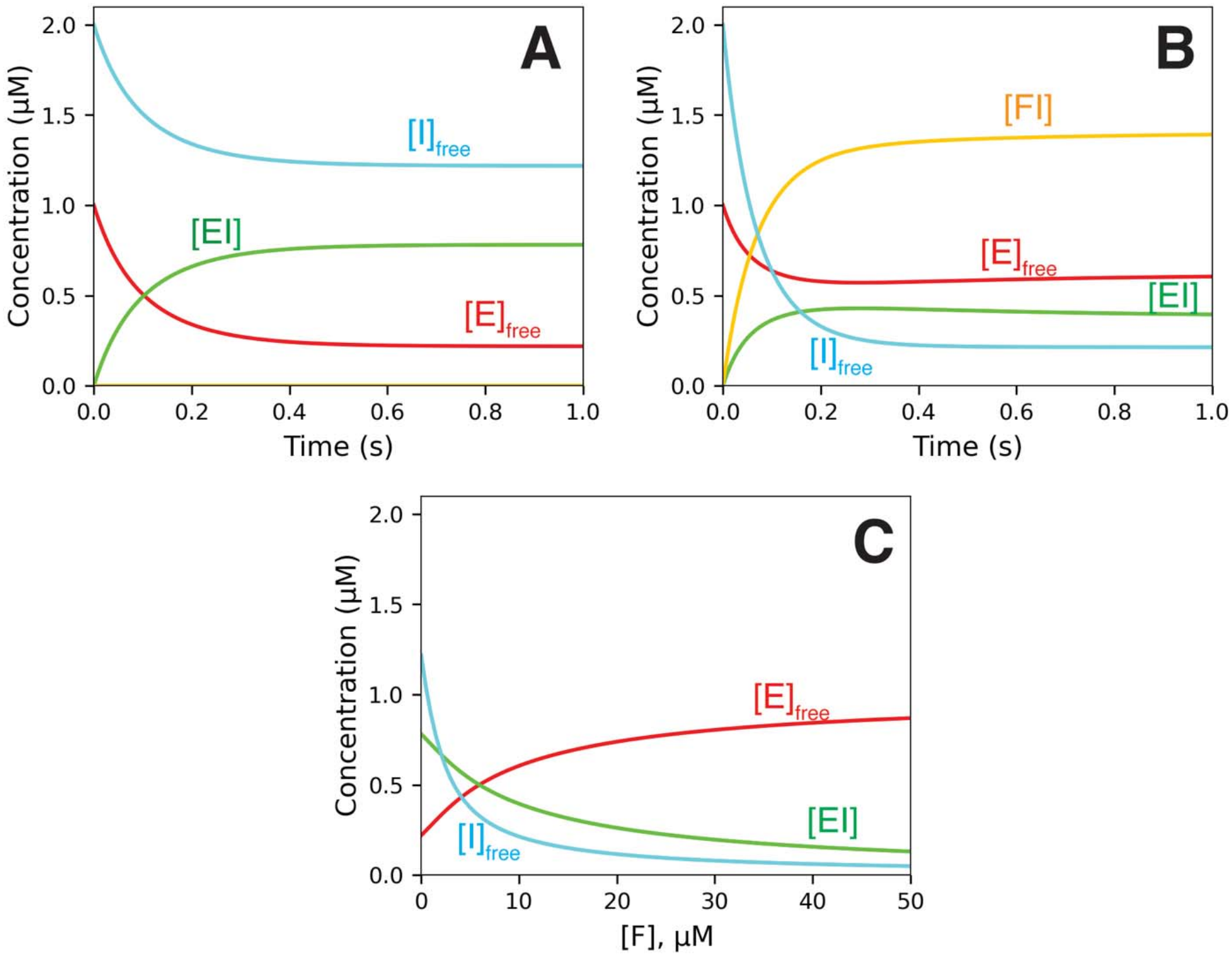
Hypothetical Effect of FABP1 Binding (*K*_d_ 0.34 µM) on the Free Concentration of a P450 Inhibitor (*K*_d_ 1.3 µM)*^a^*. *^a^*The predicted free concentrations of a P450 enzyme ([E]_free_), the inhibitor ([I]_free_), the P450-inhibitor complex ([EI), and the FABP1-inhibitor complex ([FI]) are shown. (A) Equilibration in the absence of FABP1 (F) within 1 s; (B) equilibration in the presence of 10 µM FABP within 1 s; (C) concentrations of I_free_, E_free_, and E-I complex (after 1 s) in the presence of varying concentrations of FABP1(F). The initial concentrations were [E]_0_ 1 µM, [I]_0_ 2 µM, and [F]_0_ 10 µM; *k*_on_ 10^6^ M^−1^ s^−1^ and *k*_off_ 1.3 s^−1^ for E + I ⇆ EI; *k*_on_ 10^6^ M^−1^ s^−1^ and *k_off_* 0.34 s^−1^ for F + I ⇆ FI.

In previous work,^12^ we raised the question of whether FABP1 binding can help explain differences for in vitro/in vivo predictions, such as the “CYP3A4 anomaly.” Accordingly, we addressed several questions in the present work. (i) Does FABP1 binding influence the inhibition of P450 3A4 by the classic inhibitor ritonavir, at clinically relevant concentrations? (ii) Is the model of interaction of ritonavir, FABP1, and P450 3A4 one of (a) free equilibration/equilibrium or (b) direct transfer of ritonavir from FABP1 to P450 3A4? (iii) Are the findings with FABP1 relevant in the physiological context of the high FABP1 content in human liver cytosol?

To address these questions in our in vitro system, we screened substrates and inhibitors of P450 3A4 for FABP1-binding based on two criteria: the inhibitor must bind well to both FABP1 and P450 3A4, and (ii) the drug must not bind tightly with FABP1, so as to not compete with inhibitor binding. Two well-established P450 3A4 reactions with substrates that do not bind well to FABP1 were selected, terfenadine *tert*-butyl hydroxylation and testosterone 6β-hydroxylation. Both recombinant protein and human liver microsomes were used to assess the impact that FABP1 can have on P450 inhibitors. Ten P450 inhibitors were screened for binding to FABP1, and two inhibitors were identified – ritonavir and raloxifene (*K*_d_ values ≤ 2 µM). The analysis was restricted to the drug ritonavir, a reversible inhibitor that binds tightly to both P450 3A4 and FABP1. The binding constants and kinetics of ritonavir and these two substrates to FABP1 and P450 3A4 were measured, and the effects of FABP1 on ritonavir inhibition of P450 3A4 oxidation of both drugs were used to develop a kinetic model of the interaction between FABP1-P450 3A4. We conclude that FABP1 can sequester inhibitor from P450 3A4 and potentially alter pharmacokinetic modeling and behavior.

## RESULTS

### Rationale

Our laboratory has previously published evidence that FABP1 and P450 3A4 interact and that FABP1 can directly transfer some substrates directly to P450 3A4 for oxidation.^12^ Based on these findings, we addressed the hypothesis that FABP1 can also transfer P450 inhibitors to P450s helping to enhance inhibition. Alternatively, FABP1 could sequester inhibitors to attenuate the inhibition of P450s.

### FABP1 Inhibitor-Binding Screen

Recombinant FABP1 was expressed and purified as previously described,^11, 12^ and endogenous bacterial fatty acids from the protein were removed.^11^ Attenuation of the fluorescence of the fatty acid derivative,11-dansylaminoundecanoic acid (DAUDA) was used to screen potential P450 inhibitors for FABP1-binding.^11^ Of the ten inhibitors screened (Figure S1A-R), only two were bound tightly to FABP1: ritonavir (*K_d_* 0.33 ± 0.03 µM) (Figure S2A) and raloxifene (*K_d_* 1.8 ± 0.1 µM) (Figure S1G,H). Ritonavir was selected for further study due to its selectivity for P450 3A4 inhibition (IC_50_ ∼280 nM).^16^ For simplicity of a model, two established P450 3A4 substrates were chosen that do not bind tightly to FABP1: terfenadine (*K*_d_ ≥ 30 µM) (Figure S1U) and testosterone (*K*_d_ ≥ 21 µM),^12^ in that substrates were desired that bound less tightly to FABP1 than to P450 3A4.

### Binding of Ritonavir, Terfenadine, and Testosterone to P450 3A4

The binding constants for the inhibitor ritonavir and the substrates terfenadine and testosterone were estimated with recombinant P450 3A4 by monitoring the UV-visible spectral shift in the heme Soret band. For ritonavir, binding to P450 3A4 was red-shifted (to 425 nm), yielding a red-shifted “Type II” binding spectrum and a *K*_d_ value of 0.05 ± 0.01 µM (Figure S2B). For both terfenadine and testosterone, the Soret band was blue-shifted (420 nm to 390 nm) representing a classical “Type I” P450 substrate binding spectrum and *K_d_* values of 4.1 ± 0.6 µM and 34 ± 4 µM, respectively (Figures S2C,D).

### Kinetics of Inhibitor and Drug Binding to FABP1 and P450 3A4

In order to construct models of inhibitor binding competition of FABP1 and P450 3A4 and test hypotheses, inhibitor and drug binding kinetics were measured for both FABP1 and P450 3A4. The rate of inhibitor binding to FABP1 was estimated from displacement of the DAUDA fluorophore in the DAUDA-FABP1 complex using a stopped-flow spectrofluorometer. The fluorescence attenuation observed for ritonavir binding to FABP1 was biphasic. The biphasic rates of ritonavir binding (*k*_on_) to FABP1 were 0.94 (± 0.3) × 10^6^ M^−1^ s^−1^ (fast) and 0.17 (± 0.01) × 10^6^ M^−1^ s^−1^ (slow) (Figure S3A).

The binding of substrates to P450 3A4 was monitored spectrally (as noted previously), where solutions containing P450 (1 µM) and drug solution (10 µM terfenadine or 100 µM testosterone) were rapidly mixed and the corresponding Soret spectral changes were monitored as a function of time. The binding of both ritonavir and testosterone was biphasic, as expected from prior work,^17, 18^ while terfenadine was apparently monophasic — P450 3A4 binding rates (*k*_on_) to ritonavir: 0.17 ± 0.01 × 10^6^ M^−1^ s^−1^ (fast) and 0.03 ± 0.01 × 10^6^ M^−1^ s^−1^ (slow), terfenadine: 0.11± 0.01 × 10^6^ M^−1^ s^−1^, and testosterone: 0.033 ± 0.001 × 10^6^ M^−1^ s^−1^ (fast) and 0.000096 ± 0.000014 × 10^6^ M^−1^ s^−1^ (slow) (Figure S3B-D). (The rapid-phase rate was used in subsequent modeling.)

### Kinetic Modeling of Steady-State Incubations

The effect of FABP1 on steady-state P450 3A4 reactions was modeled based on the following starting conditions: 10 µM terfenadine/2 µM ritonavir or 25 µM testosterone/0.3 µM ritonavir (for reference, the plasma *C*_max_ of ritonavir (2×/day) is 22 µM as an antiviral and 2.8 µM administered with nirmatrelvir as Paxlovid^19, 20^). A kinetic model was constructed as shown in Scheme 2, with kinetic parameters that were experimentally determined or estimated and compiled in Table 1. The prediction of the model (i.e., FABP1 and P450 3A4 compete for inhibitor binding and do not interact) was generated by setting the two proposed P450-FABP1 interaction kinetic parameters to a value of zero. The predictions of the direct transfer hypothesis (i.e., that FABP1 interacts with P450 3A4 to deliver substrates) was generated utilizing all experimentally determined parameters. The data fits were further refined by computational simulation to determine the optimal parameter values required to explain the observed in vitro kinetic data. The results of the kinetic modeling are presented in the following sections.

**Scheme 2.**
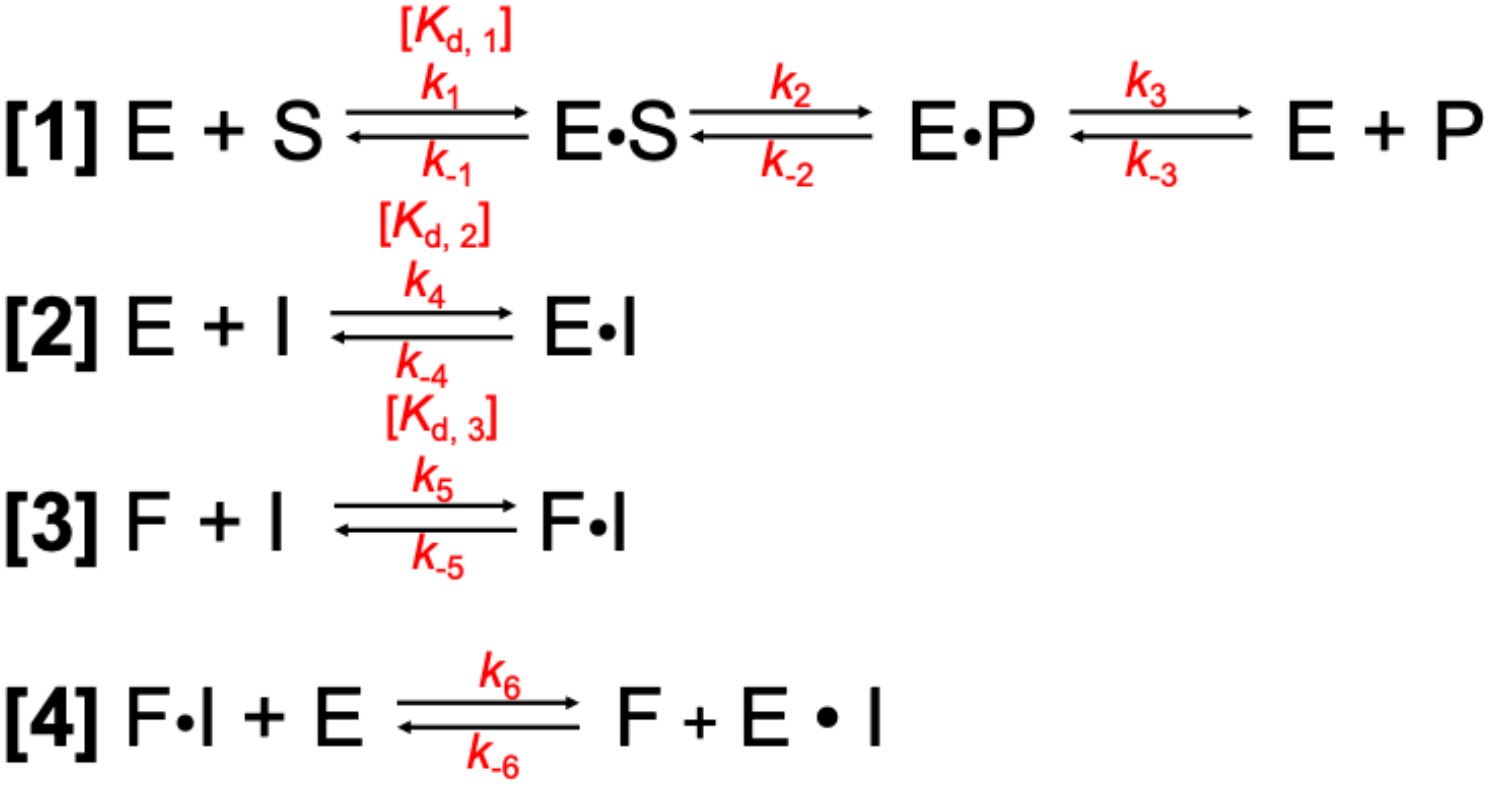
A Kinetic Model of FABP1 with Inhibitors in Drug Metabolism*^a^*. *^a^* P450 (E) binds a drug molecule (S) and oxidizes it to product (P). P450 (E) binds to inhibitor to form EI. FABP1 (F) binds to inhibitor to form a complex (FI). All dissociation constants and rate constants are labeled in red. The value of rate product *k_6_* is a critical distinguishing factor between the direct transfer and competition models. In a competition, the model predicts that E only binds to free I and E and F do not interact (i.e., *k_6_* = 0). A direct transfer model predicts that E and F do interact (i.e., *k_6_* is non-zero).

**Table 1.** Rates and Binding Constants of Drugs and Inhibitors to Recombinant Proteins*^b^*. *^b^*Italicized parameters were estimated from calculation using two known experimental values (i.e., *K*_d_ = *k*_off_/*k*_on_).

| parameter | protein | ritonavir | terfenadine | testosterone |
|---|---|---|---|---|
| *K*<sub>d</sub>, µM | FABP1 | 0.33 ± 0.03 | ≥30 | ≥14 |
|  | P450 3A4 | 0.05 ± 0.01 | 4.1 ± 0.6 | 34 ± 4 |
| *k*<sub>on</sub>, (µM<sup>-1</sup> s<sup>-1</sup>) | FABP1 | 0.94 ± 0.28 | - | - |
|  | P450 3A4 | 0.17 ± 0.01 | 0.11 ± 0.01 | 0.033 ± 0.001 |
| *k*<sub>off</sub>, s<sup>-1</sup> | FABP1 | *0.31* | - | - |
|  | P450 3A4 | *0.0085* | *0.59* | *1.122* |

### Effect of FABP1 on P450 3A4 Reactions

Recombinant P450 3A4 5× reconstitution premixes (complete with NADPH-P450 reductase (POR), cytochrome *b*_5_ (*b*_5_), and a phospholipid/cholate mixture) were utilized for in vitro assays as previously described.^21^ Assays for the detection of terfenadine and testosterone oxidation products (Scheme 3) were developed from existing methods^22,23^ and quantified using UPLC-MS and UPLC-UV, respectively. Experiments were performed either with a fixed concentration of FABP1 (5 µM) and variable amounts of ritonavir or with a varying amount of FABP1 and fixed amount of ritonavir (Figure 1A,B). The inhibition by ritonavir was attenuated in both reactions.

**Scheme 3.**
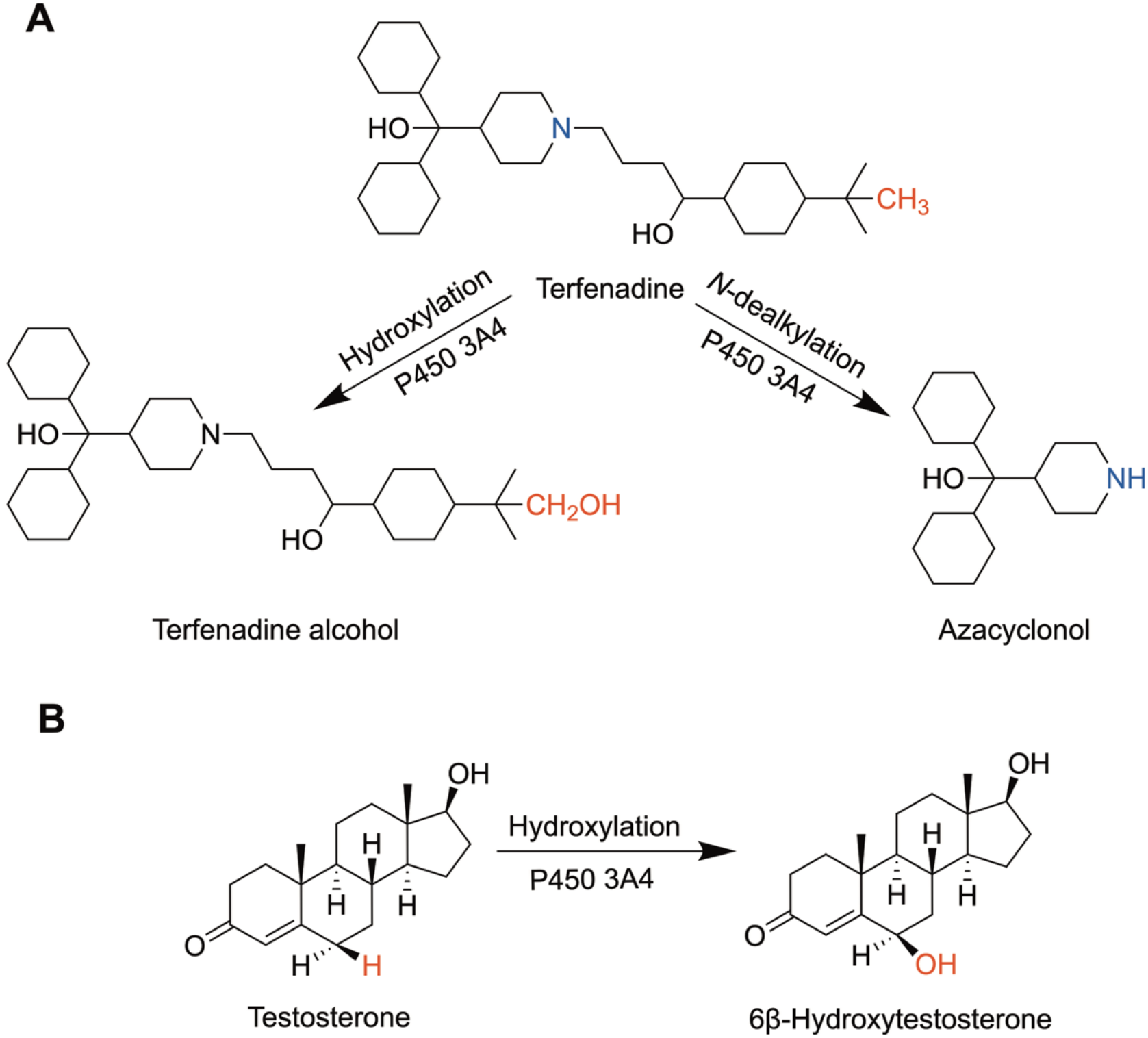
Reactions of P450 3A4 with Terfenadine and Testosterone*^a^*. *^a^* (A) P450 3A4 oxidizes terfenadine to multiple products. The hydroxylation reaction (yielding terfenadine alcohol) is the dominant reaction over the competing *N*-dealkylation reaction (rate of formation ∼9:1) yielding azacyclonol.^24^ The oxidation sites are indicated in red and blue respectively. Under these conditions the alcohol was not further oxidized to the carboxylic acid (fexofenadine) to a significant degree. (B) P450 3A4 oxidizes testosterone to form 6β-hydroxytestosterone (plus 2β-,1β-, and 15β-hydroxy testosterone^25, 26^ and some other minor products, none of which were considered here). The oxidation site is shown in red.

**Figure 1.**
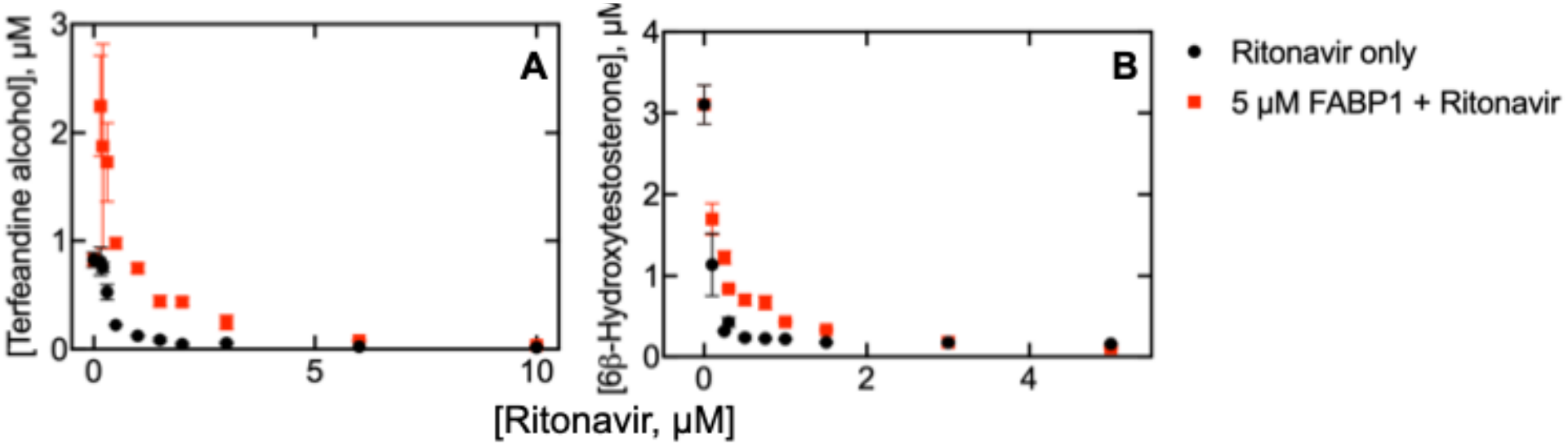
Effects of FABP1 on inhibition of P450 3A4 oxidations. (A) Ritonavir (0 to 10 μM) was added to P450 3A4 incubations (0.1 μM) containing 10 μM of terfenadine without FABP1 (black, filled circles) (IC_50_=0.93 µM) or with 5 µM FABP1 (red, solid squares) (IC_50_=1.7 µM). (B) Ritonavir (0 to 6 μM) was added to P450 3A4 incubations (0.1 μM) containing 25 μM of testosterone without FABP1 (black, filled circles) (IC_50_=0.05 µM) or with 5 µM FABP1 (red, filled squares) (IC_50_=0.12 µM). The hydroxylated product of terfenadine (terfenadine alcohol) was measured using UPLC-MS and quantified using an authentic external standard curve, and 6β-hydroxytestosterone was detected using UPLC-UV and quantified using an authentic external standard curve.

Computational kinetic models of the experiments (in KinTek Explorer software®) were developed using experimentally determined parameters, and data fits were optimized by simulation-based fitting (Table S1 and Figure S5). The data fit well to the prediction of the free drug model, and addition of the direct transfer model did not add major changes in inhibition by FABP1 for terfenadine or testosterone (Figure 2A-D). Specifically, the free drug model showed good fitting to the data, and the direct transfer model, which adds step 6 – transfer of inhibitor from FABP1 to P450 3A4, does not influence oxidation.

**Figure 2.**
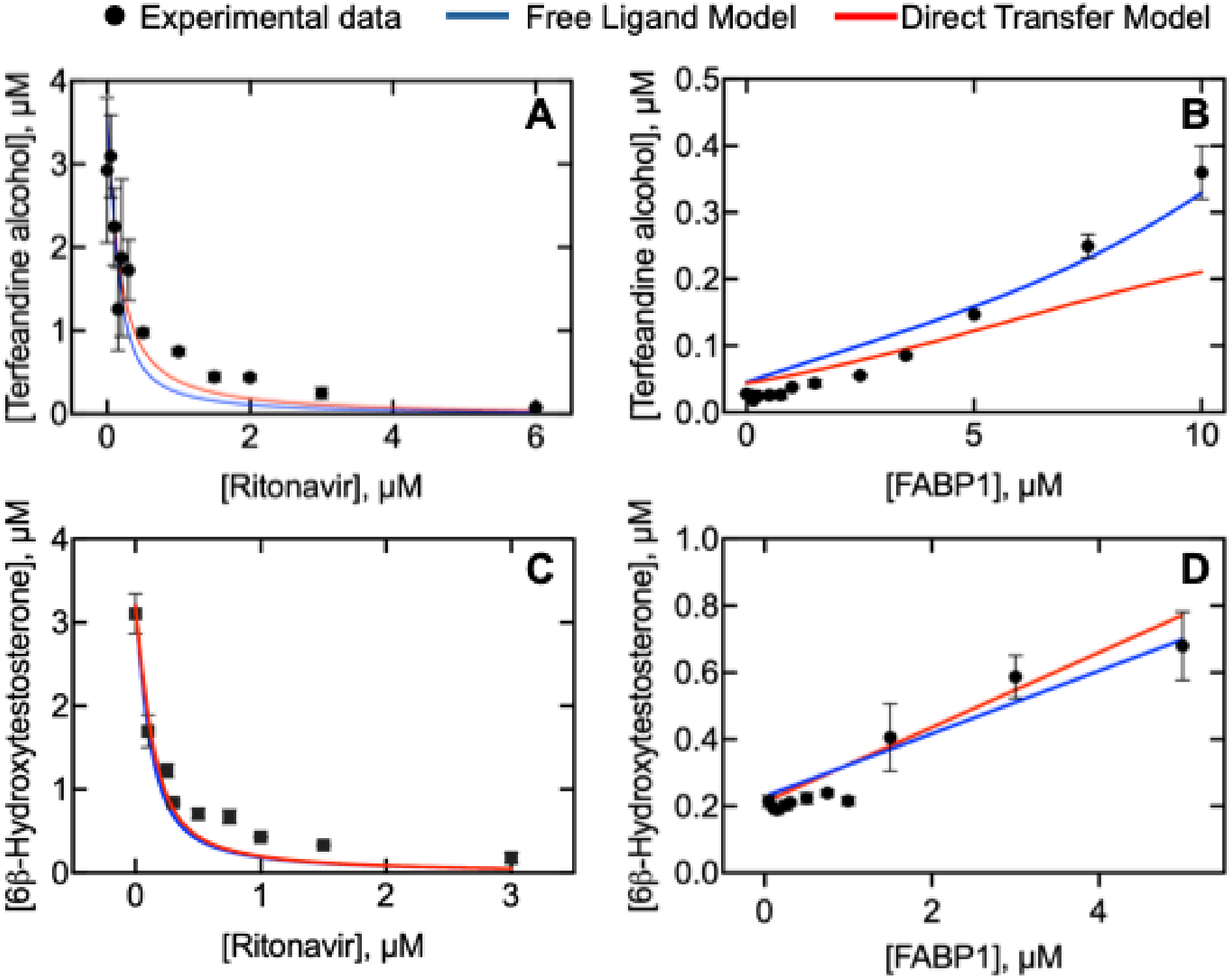
Steady-state kinetics of P450 3A4 with FABP1. Terfenadine (10 µM) was added to P450 incubations (0.1 µM) containing (A) varying amounts of ritonavir (0 µM to 6 µM) and 5 µM FABP1 and (B) varying amounts of FABP1 (0 µM to 10 µM) and 2 µM ritonavir. Testosterone (25 µM) was added to P450 incubations (0.1 µM) containing (A) varying amounts of ritonavir (0 to 3 µM) and 5 µM FABP1 and (B) varying amounts of FABP1 (0 to 5 µM) and 0.3 µM ritonavir.

### Effect of Cytosol on Microsomal Drug Incubations

To further examine the effect FABP1 may have on P450 3A4 reactions, a more complex system involving microsomal incubations was used with ritonavir and the drug substrates in the presence or absence of cytosolic protein (i.e., effectively reconstituting liver S9). Microsomal and cytosolic proteins from human liver were used (estimated FABP1 content of 4.4 nmol mg^−1^ cytosol^12^). The amount of 10^5^ × g supernatant (i.e., cytosol diluted during the preparation process) was varied (0 to 13.3 mg mL^−1^, equivalent to 50 µM FABP1) with human liver microsomes (0.25 mg protein in the presence of testosterone (10 µM) and ritonavir (2 µM)). As in the case of the recombinant FABP1 system, testosterone oxidation increased with addition of 10^5^ × g supernatant (FABP1) (Figure 3A). The experimental data were also fit by computational modeling as described earlier, using the same kinetic parameters that were used to fit testosterone oxidation in Figure 2C, D. Again, no differences in the free drug equilibrium and direct transfer models were noted (Figure S6).

**Figure 3.**
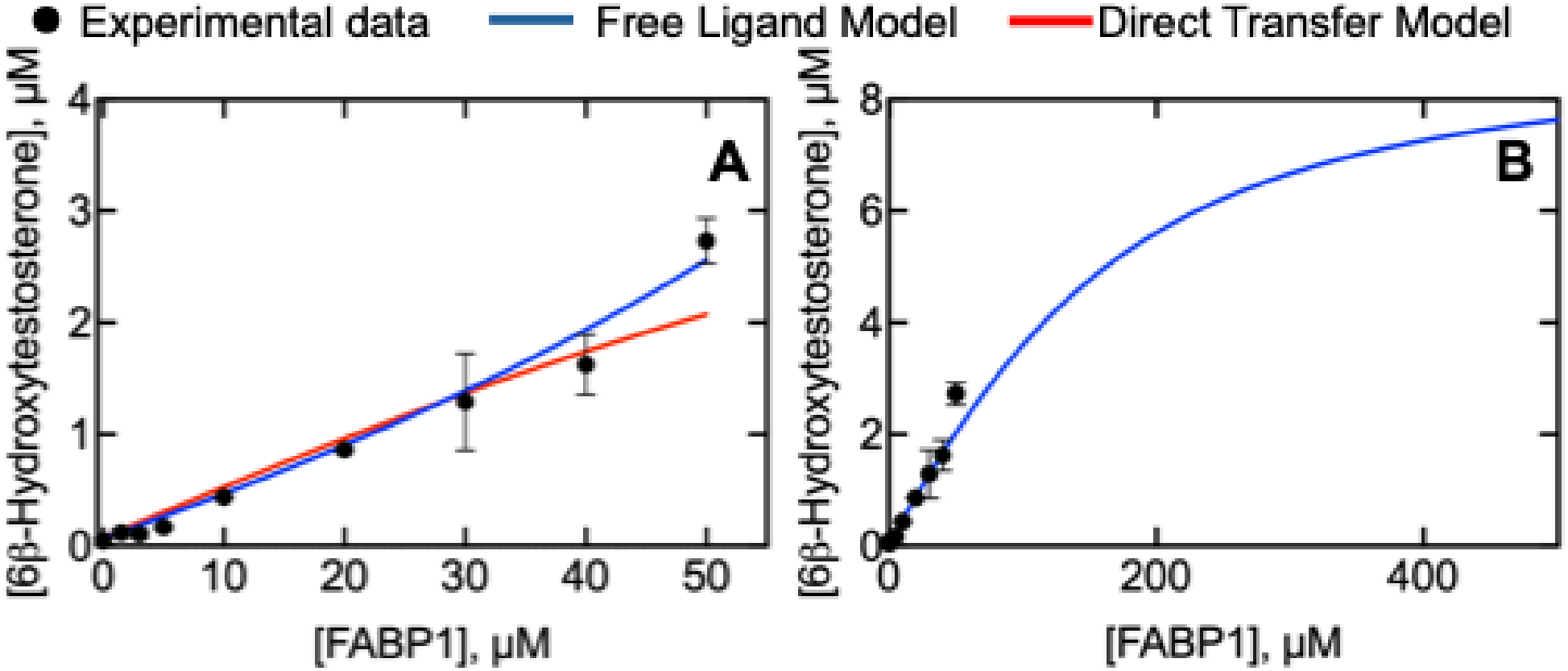
Modeled effect of human liver 10^5^ × g supernatant on microsomal testosterone metabolism. (A) Testosterone (10 µM) and ritonavir (2 µM) were added to human liver microsomes (0.25 mg) containing cytosol (0 to 13.3mg mL^−1^, equivalent to 0 to 50 µM FABP1). Plotted data points (black, closed circles) represent experimentally measured data, while the blue line (free ligand model) and red line (direct transfer model) are the modeled fits. Error bars represent the SD of ≥ 2 replicates (i.e., range). (B) The kinetic modeling from (A) was extrapolated to physiologically relevant concentrations of FABP1 (500 µM) and P450 3A4 (0.3 µM).

The kinetic model was used to extrapolate and predict the effect of FABP1 on the P450 3A4 reaction at a physiologically relevant concentration (∼500 µM) of FABP1 (Figure 3B). The effect of the addition of cytosolic protein on terfenadine alcohol formation was strong inhibition (results not shown). This inhibitory behavior, in the presence or absence of inhibitor, had been previously reported by Baba et al. with rat liver cytosol.^27^ Accordingly, the terfenadine microsomal data were not fit to our kinetic parameters due to this problematic behavior. The exact cause of this behavior has not been identified (and Baba et al.^27^ ruled out the possibility of glutathione transferase binding), but the most likely possibility involves substrate binding to something else in the 10^5^ × g supernatant (both MW < 3 kDa and MW > 3 kDa components inhibited, data not presented).

## DISCUSSION

FABP1 was shown to bind tightly to several inhibitors of drug metabolism, including ritonavir and raloxifene. Testosterone and terfenadine were selected as substrates based on their high *K*_d_ values with FABP1 (≥10 µM) and their common use in the pharmaceutical industry as model P450 3A4 substrates.^9, 27, 28^ Ritonavir was chosen not only due to its tight binding to FABP1 but its occasional use as a P450 3A4 inhibitor/booster (e.g., Paxlovid). The results show that the addition of FABP1 yielded increases in the oxidation of both terfenadine and testosterone (i.e., attenuated the inhibitory activity of ritonavir). Fitting the data to two models, free drug and direct transfer, showed that there was little difference between the two models. This finding indicated that the direct transfer model does not need to be invoked, although it is possible to occur.

It is important to note that similar results were obtained for testosterone 6β-hydroxylation using human liver microsomes and cytosol, as well as the purified proteins. The addition of 10^5^ × g supernatant or purified FABP1 increased oxidation of testosterone (Figure 3A). Extrapolating the free ligand results to physiologically relevant concentrations of both FABP1, a plateau of oxidation was observed at 200-300 µM FABP1 (Figure 3B). This indicates that there is a concentration where additional FABP1 does not have an effect. There is a caveat to this approach: the final predicted testosterone oxidation rate was similar to uninhibited values. However, the free ligand model assumes that all drug is free and there is a competition for binding. Also, this model does not account for transfer of inhibitor from FABP1 to P450 or *C*_max_ values of ritonavir. A similar experiment was attempted using terfenadine; however, increasing the cytosol concentration did not increase terfenadine oxidation but rather decreased it (vide supra, results not presented). This result is not surprising, in light of work published earlier by Baba et al.,^27^ who reported inhibition of terfenadine oxidation with the addition of human serum albumin or rat liver cytosol. Again, this direct inhibition by 10^5^ × g supernatant was not observed with testosterone hydroxylation.

The free drug hypothesis states that only unbound or free drug can cross membranes and reach targets to produce a pharmacological effect, as proposed at least 90 years ago.^29^ This concept has been discussed numerous times, particularly in light of discussion about plasma protein binding and pharmacokinetics.^30, 31^ Baba et al.^27^ reported “protein-facilitated drug metabolism and enzyme inhibition” that occurs when cytosolic protein or albumin was added to human liver microsomes. These authors noted that there were several ways in which this metabolism can occur but is likely through either direct interaction between a drug-albumin complex and microsomal membrane or by albumin being able to bind and remove inhibitory fatty acids, restoring the ability of P450 to metabolize substrates. This observation is important to note within the concept of the free drug hypothesis and does not contradict it. The free drug hypothesis states that only unbound or free drug can cross membranes and reach targets to produce a pharmacological effect. However, Baba et al.^27^ and our own laboratory have shown that even if a substrate is bound to an intracellular protein, e.g. FABP1 or albumin (or lipid micelles), it can still reach P450s^11, 12, 32^ (and other drug-metabolizing enzymes). Although albumin was considered in the context of the work of Baba et al.,^27^ its intra-hepatocellular concentration is only ∼ 20 µM^12^ and this is probably not relevant for most drugs in that the FABP1 concentration is ∼ 400 µM.^10, 11^ Baba et al.^27^ also considered a potential role for glutathione transferase (GST) as an intracellular binding protein (the intracellular concentration of GST A1-1 is 100-160 µM in human liver cytosol,^12^ and that enzyme has been shown to act as a “ligandin,”^33, 34^ but our limited assays have not shown this to have high affinity for several drugs.^12^ The binding of drugs to FABP1 had been observed many years ago,^35–38^ but only recently has this phenomenon been considered in the context of drug pharmacokinetics.^10, 12^

As mentioned above, our results are consistent with a free drug model but do not exclude the possibility of some direct transfer for ritonavir from FABP1 to P450 3A4. Using KinTek Explorer® modeling,^39^ we were able to estimate the on and off rates for ritonavir being transferred to P450 3A4. However, these may be less than ideal fits in that *K*_i_ does not necessarily equal *K*_d_. As has been noted previously, there are several additional complications with using ritonavir as a P450 inhibitor. A single-step binding, competitive model of inhibition of P450 3A4 ritonavir was used here. Previous studies on ritonavir have suggested that the drug is a competitive inhibitor, is a mixed competitive/non-competitive P450 3A4 inactivator, is a mechanism-based inhibitor, and forms a “metabolic intermediate complex (with the heme iron, after oxidation” (as reviewed by Sevrioukova and Poulos.^18^) In the work here, most of the experiments were done with concentrations of ritonavir < *C*_max_,^19, 20^ in order to avoid some potential issues. Sevrioukova and Poulos^18^ reported a crystal structure of P450 bound with ritonavir, which can by itself explain the inhibition (the work also reported a lowering of the oxidation-reduction potential (*E*_m,7_) of the ferric iron after binding). Consistent with the report of Sevrioukova and Poulos,^18^ our own work showed that the binding of several inhibitors to P450 3A4, including ritonavir, is a multistep process, leading to inhibition, presumably due to conformational changes.^16, 40^ Some of the complexity may have consequences in the consideration of the interactions of FABP1 with P450 3A4.

Ritonavir was shown to be sequestered by FABP1, leading to increased rate of oxidation of the P450 3A4 substrates terfenadine and testosterone. This will not always be the case for every ligand or inhibitor, as reflected in the *K*_d_ values we have measured for both P450 and FABP1 (Figure S1). Our previous P450 3A4 work has shown that FABP1 can directly transfer some substrates to P450 3A4 for metabolism. More research needs to be done to determine how FABP1 interacts with different substrates and inhibitors as well as other P450s, and recent work by the Isoherranen laboratory^15^ has reported increased rates of metabolism of P450 2C9 substrates in the presence of FABP1, indicative of facilitated transfer. This presents a challenge in drug screening, in that not all P450 substrates bind FABP1 tightly.

## CONCLUSIONS

We have demonstrated that the binding of both some substrates and inhibitors to FABP1 and influence the activity of P450 3A4, at least in some in vitro settings. Determining which P450 substrates bind to FABP1 should aid in better prediction of metabolism in moving from in vitro measurements to in vivo predictions and clinical evaluation. One of the remaining needs is for development of higher throughput screening assays to accurately identify molecules that bind tightly to FABP1 and further test their significance. Another question is what fraction of the FABP1 in human liver is unoccupied by endogenous compounds and available for binding drugs and inhibitors. As pointed out earlier, these phenomena may be important in resolving some of the discrepancies regarding in vitro-in vivo drug predictions for both drug clearance and drug-drug interactions.

## EXPERIMENTAL PROCEDURES

### Materials

Chemicals were generally obtained from Millipore-Sigma-Aldrich, Cayman Chemicals, or Thermo Fisher unless otherwise noted. All purchased chemicals were marketed with a stated purity of ≥ 95%. The fluorophore DAUDA was synthesized and characterized as previously described by McCarty et al.^11^

### Proteins

Recombinant proteins were expressed in *Escherichia coli* and purified to electrophoretic homogeneity. An SDS-PAGE gel image of all recombinant proteins examined was previously reported by McCarty et al.^12^

A full-length N-terminally GST-tagged, C-terminally hexahistidine-tagged FABP1 construct was expressed in *E. coli* and purified, digested (to remove the GST tag), and delipidated as previously described.^11^

Expression and purification of P450 3A4, POR, and *b_5_* were done as previously described.^12, 41–43^ Enzyme concentrations were estimated spectrophotometrically as described previously.

### Human Liver Microsomes and Cytosol

Microsomal and cytosolic protein (10^5^ × g supernatant) were isolated from human liver (10 pooled donor livers, ∼ 5 g each, 50 g total) as described in detail earlier.^11^ Quality assessment and estimation of FABP1 concentration was done as described by McCarty et al.^12^

### Equilibrium Binding Titrations of FABP1 and P450 3A4 with Drugs

The DAUDA displacement procedure for ligand binding to FABP1 was previously reported by McCarty et al.^11^ In brief, 0.5 µM FABP1 was incubated with 0.25 µM DAUDA and attenuation was measured in an OLIS DM-45 spectrofluorometer (On-Line Instrument Systems, Athens, GA). Excitation was at 335 nm. All substrates were prepared in C_2_H_5_OH, and the organic solvent composition was ≤ 2% (v/v).

Substrate binding to P450 3A4 was assessed via difference spectroscopy using 1 µM protein dissolved in potassium phosphate buffer (100 mM, pH 7.4) in 1 cm glass or plastic cuvettes, as described, except for ritonavir.^16^ Ritonavir binding was assessed using 10 cm cylindrical long-path cell to reduce protein concentration and measure the tighter binding dissociation constant. In brief, substrate was added to P450 3A4 (0.1 µM) in potassium phosphate buffer (100 mM, pH 7.4) for a total of 25 mL. All substrate solutions were prepared in C_2_H_5_OH, and the organic solvent composition was ≤ 2% (v/v).

### Estimation of *k_on_* Rates

All experiments were performed at 23 °C in an OLIS-RSM 1000 stopped-flow spectrophotometer or spectrofluorometer, collecting UV-visible data every 1 ms with slit widths of 1.24 mm (8 mm bandpass) and gratings with 400 lines/mm and 500 nm blaze. All reagent solutions contained components at twice their desired final concentrations to account for a two-fold dilution that occurs when mixing in the chamber.

### P450 3A4 with Drugs

Drug binding rates to P450 3A4 were performed as described previously,^16^ using 1 µM enzyme in 100 mM potassium phosphate buffer (pH 7.4). Substrate solutions were prepared in the same buffer with ethanolic substrate solutions diluted to 1% (v/v) in the experiment.

### FABP1 with Drugs

As described previously, ligand binding rates to FABP1 were assessed via DAUDA displacement.^11^

### Steady-State Kinetic Assays

P450 3A4 was reconstituted for assays with POR and *b*_5_ using a phospholipid/cholate 5× premixture reported previously.^21, 41^ The final reagent concentrations included: P450 3A4 (0.10 µM), POR (0.20 µM), *b*_5_ (0.01 µM), sodium CHAPS (0.10 mg mL^−1^)-phospholipid mixture (0.10 mg mL^−1^), reduced glutathione (3 mM), MgCl_2_ (30 mM), and potassium HEPES (50 mM, pH 7.4). The P450 3A4 steady-state reactions were preincubated (5 min, 37 °C) prior to initiation with an NADPH-regenerating system containing the following final components: glucose 6-phosphate (10 mM), NADP^+^ (0.5 mM), and yeast glucose 6-phosphate dehydrogenase (2 µg mL^−1^).^44^ All substrates were aliquoted in C_2_H_5_OH, and the final organic concentrations did not exceed ≤ 2% (v/v).

For the reactions with recombinant FABP1, the concentration range (0 to 10 µM or 0 to 6 µM) was achieved via dilution of protein stock solutions (442 µM) in potassium phosphate buffer (100 µM, pH 7.4) containing NaCl (100 mM).^11^ With addition of FABP1 or P450 3A4, the addition of the final component was added during preincubation (∼5 min prior to reaction preincubation in 37 °C water bath).

### Reactions with Terfenadine

Incubations of P450 3A4 with terfenadine were performed based on published procedures,^22, 24^ with slight modification. In brief, the general procedure described above was used, and reactions (0.10 mL) were allowed to proceed for 15 min (37 °C) and were stopped with addition of 100 µL CH_3_CN. The sample was mixed with a vortex device for ∼3 s. The reactions were subjected to centrifugation at ∼9,000 × g in a benchtop IEC Micromax centrifuge for 10 min. An aliquot of the supernatant (100 µL) was transferred to each autosampler vial for analysis.

Samples (held at 25 °C) were injected (10 µL) on a Waters BEH octadecylsilane UPLC column (2.1 × 50 mm, 1.7 µm, held at 40 °C) at flow rate of 0.3 mL min^−1^ using a Waters Acquity UPLC system. Analytes were separated using a linear gradient (A) 0.1% HCO_2_H in H_2_O and (B) 0.1% HCO_2_H in CH_3_CN as follows (all % B, v/v): 0 min, 5%; 1.00, min 5%; 11.00, min 95%, and 12 min, 5%. The column eluate was introduced into a Waters Acquity Ada (single quadrupole) online mass spectrometer operating in the positive ESI mode with a cone voltage of 15 V, sampling frequency of 10 Hz, scanning from *m/z* 100 to 900. Data were processed using the MassLynx software (Waters). The reaction products were detected as the protonated parent ion, MH^+^ (terfenadine, *m/z* 472 and terfenadine alcohol, *m/z* 488).

Representative chromatograms of terfenadine incubations and UPLC-HRMS spectra of metabolites are presented in Figure S4A,B).

### Reactions with Testosterone

Incubations of P450 3A4 with testosterone were performed based on published procedures with several modifications.^16, 24^ In brief, the general procedure described above was used, with reactions (100 µL) were allowed to proceed for 5 min (37 °C) before stopping the reaction with addition of 100 µL CH_3_CN and was mixed with a vortex device for ∼3 s. The reactions were subjected to centrifugation at ∼9,000 × g in an IEC MicroMax benchtop centrifuge for 10 min. The upper 100 µL supernatant was transferred to a new HPLC vial.

Samples (held at 25 °C) were injected (10 µL) on a Waters BEH octadecylsilane (C_18_) UPLC column (2.1 × 50 mm, 1.7 µm, held at 40 °C) at flow rate of 0.4 mL min^−1^ using a Waters Acquity UPLC system. Analytes were separated using a linear gradient (A) 0.1% HCO_2_H in H_2_O and (B) 0.1% HCO_2_H in CH_3_CN as follows (all % B, v/v): 0 min, 5%; 0.10 min, 5%; 2.50 min, 100%; 4.00 min, 100%; 4.10 min, 5%; and 6.00 min, 5%. The product 6β-hydroxytestosterone was detected using a Waters Acquity photodiode array detector set at 245 nm and quantified via comparison to a 10-point analytical external standard curve of 6β-hydroxytestosterone using MassLynx software (Waters).

Representative chromatograms of testosterone and testosterone metabolites are presented in Figures S4C,D).

### Reactions with Human Liver Microsomes

Reactions with microsomes and 10^5^ × g supernatant followed a similar format as described for each substrate above. In brief, reactions (0.5 mL) included human liver microsomes (0.5 mg protein mL^−1^) in buffer (100 mM potassium phosphate (pH 7.4)) containing substrate (10 µM) and ritonavir (2 µM). Dilutions of human liver 10^5^ × g supernatant (16.6 mg protein mL^−1^ stock solution) were prepared in 100 mM potassium phosphate buffer (pH 7.4) and were added to reactions during preincubation (5 min prior to reaction initiation). Terfenadine reactions were run for 15 min, and testosterone reactions were run for 10 min (both at 37 ° C). Reactions were initiated as previously described, quenched with 5 mL of CH_2_Cl_2_, mixed with a vortex device, and separated by centrifugation (10^3^ × g, 5 min) – 4 mL of the organic layer was dried under nitrogen, and the dried residue remaining after solvent evaporation was reconstituted in 100 µL of CH_3_CN. Samples were then analyzed using the above terfenadine and testosterone methods.

### Data Analysis

All data was analyzed using Prism (v11.2.0) or KinTek Global Kinetic Explorer (Version v11.1.1) (Copyright Kenneth A. Johnson and KinTek Corporation®). All experiments unless noted otherwise were performed in duplicate.

## ASSOCIATED CONTENT

### Data Availability Statement

All relevant data are included in the manuscript and the Supporting Information.

### Supporting Information

The Supporting Information is available free of charge at https://pubs.acs.org/doi/10.1021/acs.jmedchem.xxxx

This article contains Supporting Information. Estimation of binding constants (*K*_d_) of inhibitors with FABP1 and binding constants (*K*_d_) of ritonavir, terfenadine and testosterone with FABP1 and P450 3A4l estimation of rates of binding (*k*_on_) of ritonavir, terfenadine, and testosterone to FABP1 and P450 3A4; UPLC-UV and -MS analyses of testosterone and terfenadine; rates and binding constants used in KinTek modeling of drugs and inhibitors to recombinant proteins; KinTek modeling of terfenadine hydroxylation and testosterone 6β-hydroxylation with FABP1, P450 3A4, and ritonavir mixtures; and KinTek modeling of human liver microsomes and 10^5^ × g supernatant with ritonavir and testosterone.

### Author Contributions

This manuscript was written with contributions from all authors, and each author has approved the final version. F.P.G. conceptualization; H.A.H. and F.P.G. methodology; H.A.H. validation; H.A.H., H.G.E., and D. L. D. P. formal analysis; H.A.H., H.G.E., and D. L. D. P. investigation; H.AH. writing-original draft; H.A.H., H.G.E., and F.P.G. writing-review and editing; H.A.H. visualization; F.P.G. supervision; F.P.G. project administration; F.P.G. funding acquisition.

### Funding

This work was supported by a grant from the National Institute of General Medical Science (R35 GM151905). The content is solely the responsibility of the authors and does not necessarily represent the official views of the National Institutes of Health. This material is also based upon work supported by the National Cancer Institute Training Grant (NCI T32CA119925) and the American Heart Association Postdoctoral Fellowship (26POST1542006) (https://doi.org/10.58275/AHA.26POST1542006.pc.gr.240473). Any opinions, findings, and conclusions or recommendations expressed in this material are those of the author(s) and do not necessarily reflect the views of the National Institute of Health or the American Heart Association.

### Notes

The authors declare no competing financial interest.

## ACKNOWLEDGEMENTS

We thank J. G. Chapman and L. Liu for the preparation of *b_5_* and POR, respectively. We also thank K. Trisler for assistance in preparation of the manuscript and K. D. McCarty for comments on the manuscript.

## ABBREVIATIONS

ESI: (positive ion) electrospray ionization
FABP1: fatty acid binding protein 1
HPLC: high performance liquid chromatography
HRMS: high resolution mass spectrometry
LC-MS: liquid chromatography mass spectrometry
P450 (or CYP): cytochrome P450
UPLC: ultraperformance liquid chromatography

