## Supplemental Information for "Influence of Intracellular Fatty Acid Binding Protein 1 on the Inhibition of Cytochrome P450 3A4 by Ritonavir"

f.guengerich@vanderbilt.edu

**Table of Contents**

**Figure S1.** Estimation of binding constants (*K*_d_) of inhibitors with FABP1. ……………………..….…S-2

**Figure S2.** Estimation of binding constants (*K*_d_) of ritonavir, terfenadine and testosterone with FABP1 and P450 3A4. ……………………..………………………………………………………………………….S-4

**Figure S3.** Estimation of rates of binding (*k*_on_) of ritonavir, terfenadine, and testosterone to FABP1 and P450 3A4. ……………………..….……………………………………………………………………..S-5

**Figure S4.** UPLC-UV and -MS analyses of testosterone and terfenadine. ………………………..….…S-6

**Table S1.** Rates and Binding Constants used in KinTek Modeling of Drugs and Inhibitors to Recombinant Proteins……………………..………………………………………………………………………….…S-7

**Figure S5.** KinTek modeling of terfenadine hydroxylation and testosterone 6β-hydroxylation with FABP1, P450 3A4, and ritonavir mixtures. ………………………………………………………………..….…S-8

**Figure S6.** KinTek Modeling of human liver microsomes and 10^5^ × g supernatant with ritonavir and testosterone. ………………………………………………………………………………..……..….…S-11

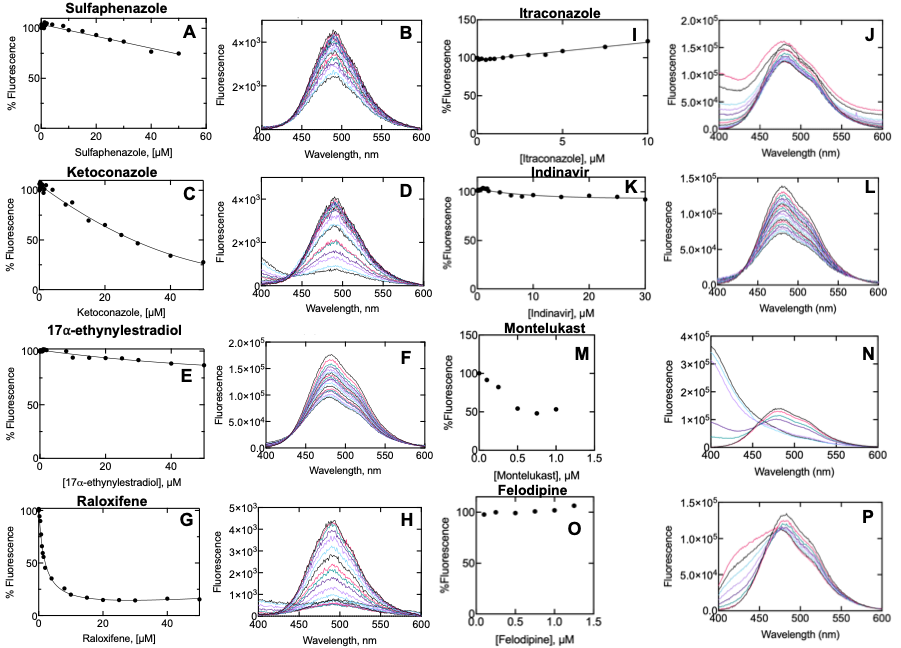

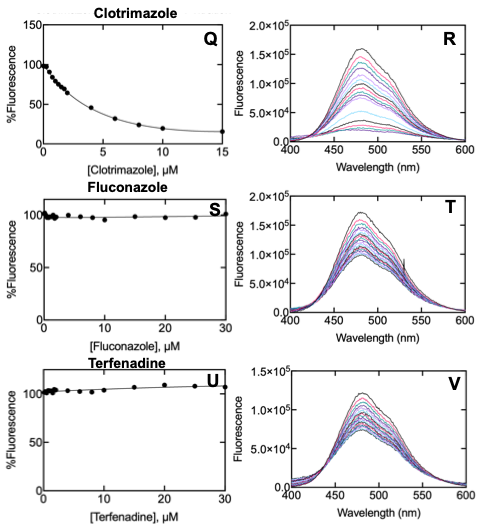

**Figure S1.** Estimation of binding constants (*K*_d_) of inhibitors with FABP1. A complex of FABP1 (0.5 μM) and DAUDA (0.25 μM) was titrated with ethanolic solutions of (A-B) sulfaphenazole, (C-D) ketoconazole, (E-F) 17⍺-ethynylestradiol, and (G-H) raloxifene (*(K_d_* 1.8 ± 0.1 µM), (I-J) itraconazole, (K-L) indinavir, (M-N) montelukast, (O-P) felodipine, (Q-R) clotrimazole (*K_d_* 7.0 ± 1.0 µM), (S-T) fluconazole, and (U-V) terfenadine. Fluorescence emission (482 nm) was recorded and normalized to the starting fluorescence values (excitation was at 335 nm).

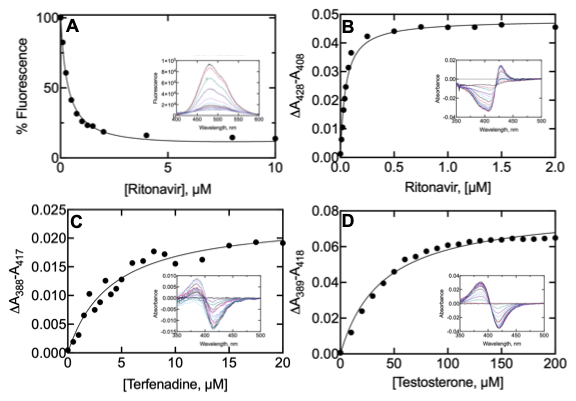

**Figure S2.** Estimation of binding constants (*K*_d_) of ritonavir, terfenadine, and testosterone with FABP1 and P450 3A4. A complex of FABP1 (0.5 μM) and DAUDA (0.25 μM) was titrated with an ethanolic solution of (A) ritonavir and fluorescence emission (482 nm) was recorded and normalized to the starting fluorescence values (*K_d_* 0.33 ± 0.03 µM). (B) P450 3A4 (1 μM) was titrated with ethanolic solutions of (B) ritonavir, (C) terfenadine, and (D) testosterone. A blue-shifted (420 to 390 nm) heme Soret spectrum was observed with terfenadine and testosterone (C and D, inset), while a slightly red-shifted spectrum was observed with ritonavir (B, inset). The *K*_d_ values for (B-D) are 0.05 ± 0.01 µM, 4.1 ± 0.6 µM, and 34 ± 4 µM, respectively. All experimental data were fit to single hyperbolic equations except B, which was fit to a quadratic equation.

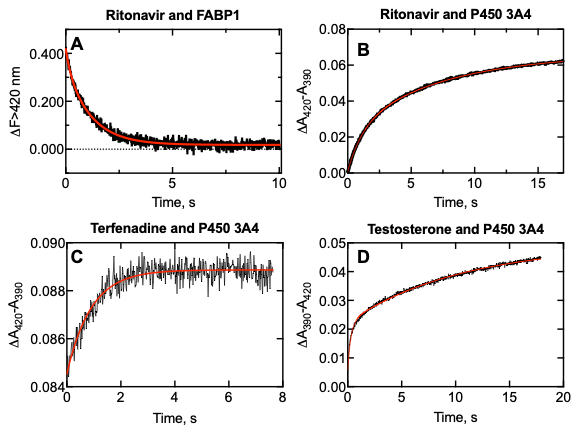

**Figure S3.** Estimation of rates of binding (*k*_on_) of ritonavir, terfenadine, and testosterone to FABP1 and P450 3A4. A complex of FABP1 (1 μM) and DAUDA (1 μM) was rapidly mixed with 5 μM solution of (A) ritonavir and the total fluorescence output (excitation 335 nm, emission ≥420 nm) of the mixture was recorded. (A) The *k*_on_ rate of ritonavir binding to FABP1 for the fast phase was 0.94 (± 0.27) × 10^6^ M^–1^s^–1^ (slow rate, 0.17 (± 0.01) × 10^6^ M^–1^ s^–1^), (B-D) P450 3A4 (1 μM) was rapidly mixed with (B) 5 μM ritonavir, (C) 10 µM terfenadine, and (D) 100 µM testosterone, all in potassium phosphate buffer (100 mM, pH 7.4). The heme Soret spectrum was blue-shifted (420 to 390 nm) after mixing as each substrate bound to P450 3A4. (B) The *k*_on_ rate of the fast phase of ritonavir binding to P450 3A4 was 0.17 (± 0.01) × 10^6^ M^–1^ s^–1^ (slow rate, 0.03 (± 0.01) × 10^6^ M^–1^ s^–1^), (C) the *k*_on_ rate of terfenadine binding to P450 3A4 was 0.11 (± 0.01) × 10^6^ M^–1^ s^–1^, and (D) the *k*_on_ rate of testosterone binding to P450 3A4 was was 0.033 (± 0.001) × 10^6^ M^–1^ s^–1^ (slow rate, 0.000096 (± 0.00001) × 10^6^ M^–1^ s^–1^). Curve fits to exponential equations are represented as red lines (all double exponentials except C). Each trace represents the average of ≥5 individual experiments.

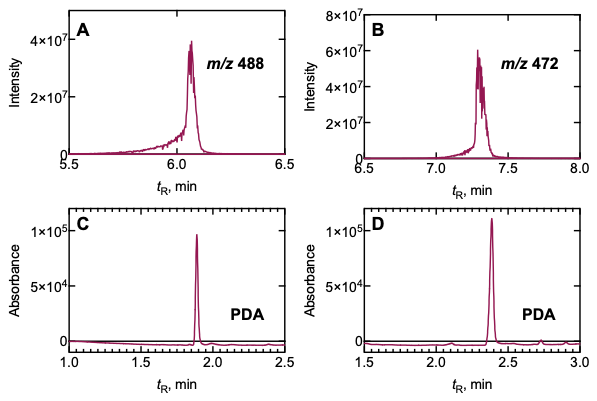

**Figure S4.** UPLC-MS and -UV analyses of terfenadine and testosterone. UPLC-ESI MS extracted ion chromatograms of (A) terfenadine alcohol (100 pmol injected) (*m/z* 488), and (B) terfenadine (100 pmol injected) (*m/z* 472). (C) Photodiode array (192 to 300 nm) UPLC trace of analytical standard of 6β-hydroxytestosterone (100 pmol injected). (D) Photodiode array (192 to 300 nm) UPLC trace of analytical standard of testosterone (100 pmol injected).

**Table S1.** **Rates and Binding Constants used in KinTek Modeling of Drugs and Inhibitors to Recombinant Proteins**

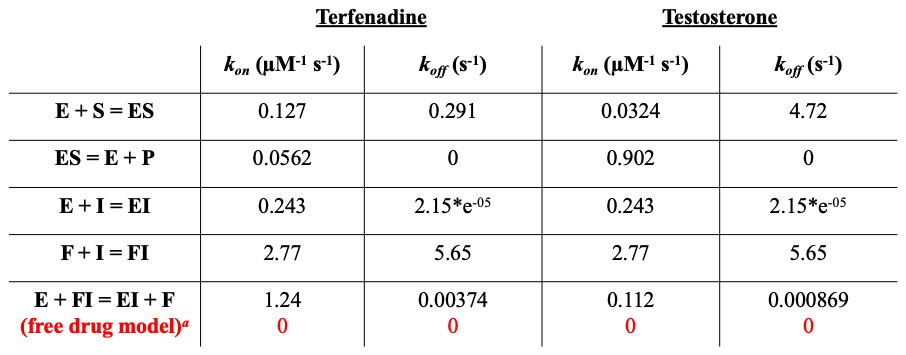

***^a^***Values for the direct transfer model are reported in the first row and for the free drug model in the second row (in red).

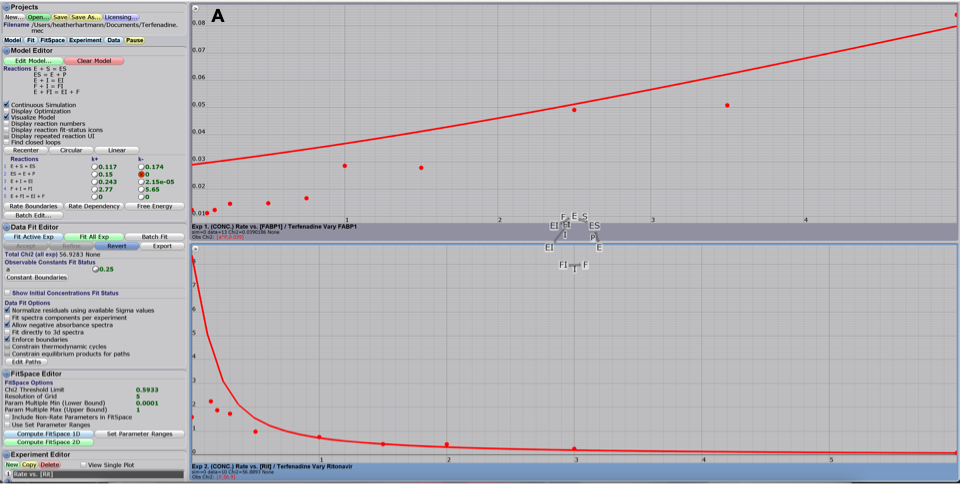

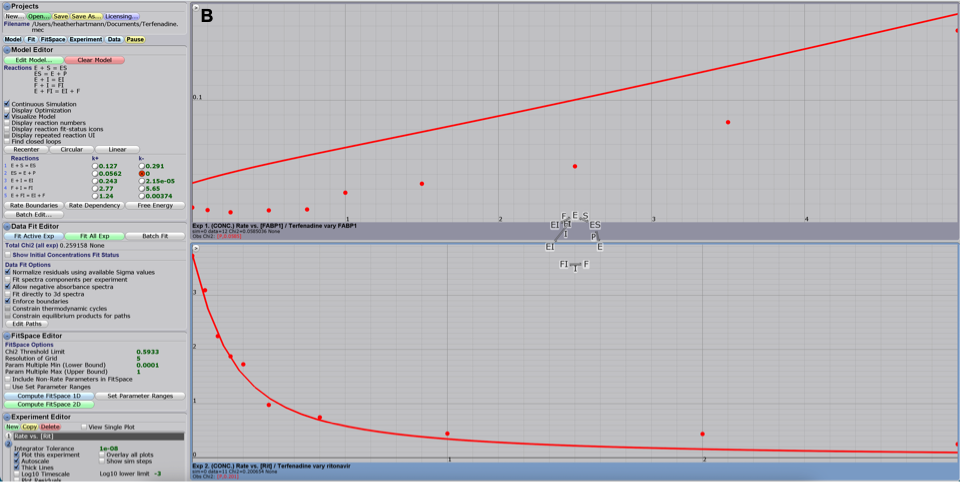

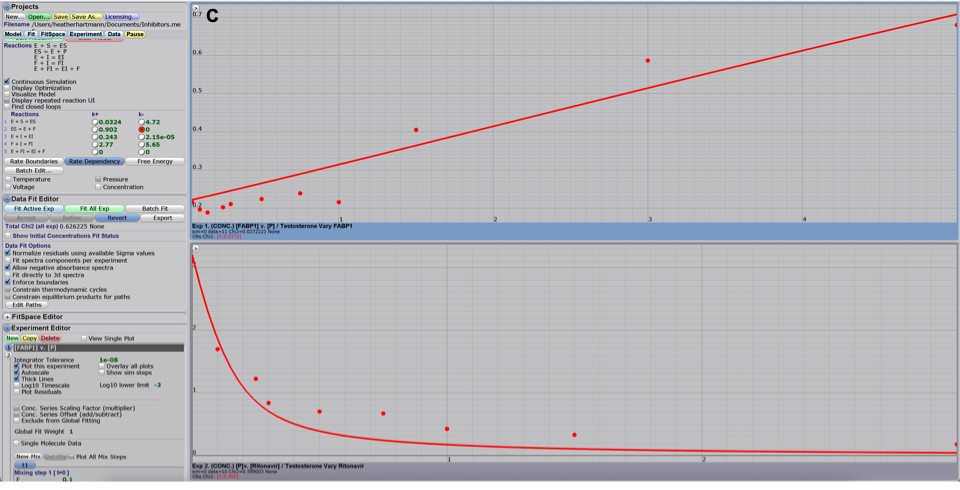

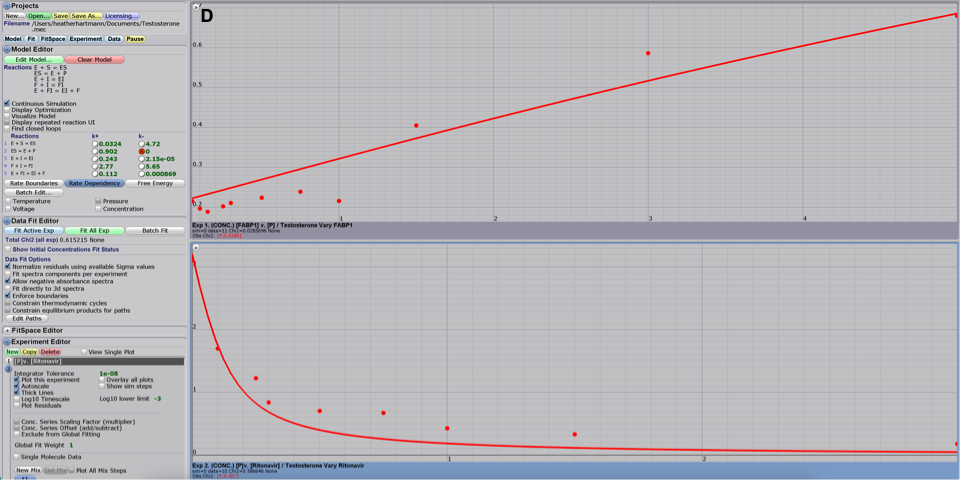

**Figure S5.** KinTek modeling of terfenadine hydroxylation and testosterone 6β-hydroxylation with FABP1, P450 3A4, and ritonavir mixtures. The points are experimental data and the lines are the fits developed with the modeling. KinTek modeling of: (A) terfenadine hydroxylation (free drug model) with varying FABP1 concentrations (top) and varying ritonavir concentration (bottom), (B) terfenadine hydroxylation (direct transfer model) with varying FABP1 concentrations (top) and varying ritonavir concentrations (bottom), (C) testosterone 6β-hydroxylation (free drug model) with varying FABP1 concentrations (top) and varying ritonavir concentrations (bottom), and (D) testosterone (direct transfer model) with varying FABP1 concentrations (top) and varying ritonavir concentrations (bottom).

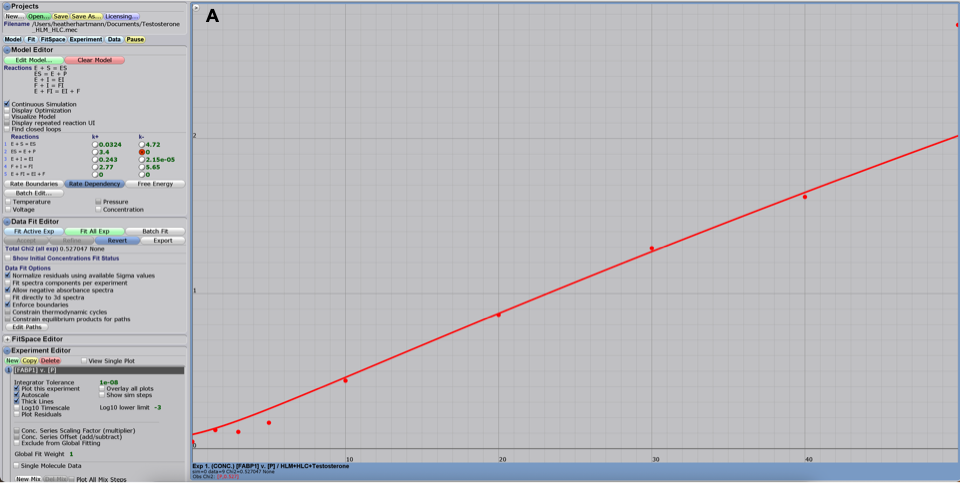

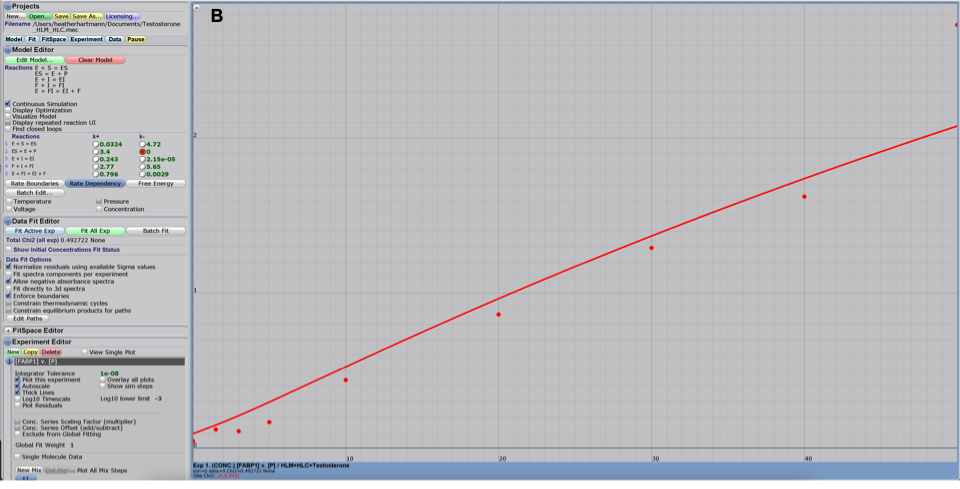

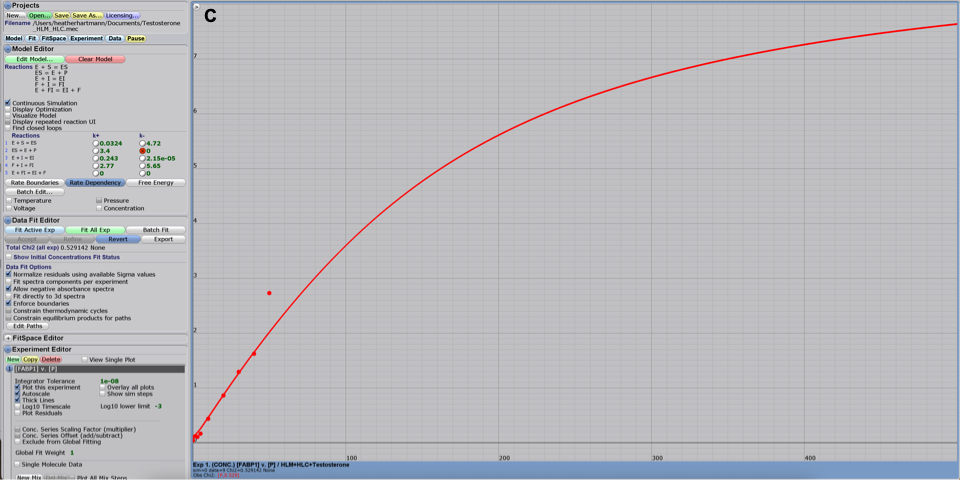

**Figure S6.** KinTek modeling of human liver microsomes and 10^5^ × g supernatant with ritonavir and testosterone. KinTek modeling of: (A) testosterone 6β-hydroxylation (free drug model) with varying concentrations of 10^5^ × g supernatant (presented as [FABP1]), (B) testosterone 6β-hydroxylation (direct transfer model) with varying concentrations of 10^5^ × g supernatant (presented as [FABP1]), and (C) testosterone 6β-hydroxylation (free drug model) with varying FABP1 concentrations to 500 µM (mimicking liver cytosol concentration).
